# *cellink* bridges donor genotypes and single-cell profiles for end-to-end single-cell genetics

**DOI:** 10.64898/2026.12.04.771383

**Authors:** Lucas Arnoldt, Jan P. Engelmann, Eva Holtkamp, Antonio Nappi, Ayshan Aliyeva, Marcel Mück, Lorenzo Consoli, Gonçalo Pinto, Eljas Roellin, Ilan Gold, Selman Özleyen, Edoardo Giacopuzzi, CARDINAL Consortium, David A. van Heel, Nicole Soranzo, Julien Gagneur, Oliver Stegle, Brian Clarke, Francesco Paolo Casale, Fabian J. Theis

## Abstract

Single-cell profiling of genotyped donors reveals genetic effects at cellular resolution and links disease variants to cell types. However, genotype and single-cell data are distributed across separate files in tool-specific formats, so linking them into workflows requires tedious manual integration and conversion. Here we introduce *cellink*, a Python framework for genetic analysis of single-cell omics data. Its core object, *HiData*, stores donors, samples, and cells in one multi-scale format that stays synchronized under filtering and reads donors quickly and lazily. Beyond genotypes, *HiData* can store any donor- or sample-specific data, such as clinical records or sample representations. On *HiData*, *cellink* runs single-cell genetics workflows, from association testing and fine-mapping to sequence-model scoring, colocalization, and GWAS enrichment. At *XCL2*, where fine-mapping alone of the CARDINAL UK Biobank cohort leaves several candidate causal variants in CD8⁺ effector-memory T cells, *cellink* prioritizes the one that then replicates in both Genes & Health cohorts and OneK1K.

---

Genetic effects on gene expression are increasingly mapped at single-cell resolution. Early studies examined PBMC cohorts, ranging from an early cell-type-specific *cis*-eQTL study^2^ to a population-scale atlas^3^ covering 14 cell types. Subsequent work extended this approach to specific tissues and diseases, including blood and gut in inflammatory bowel disease (IBD)^4^ and the cerebellum in essential tremor^5^. At consortium scale, datasets now span millions of cells^6^.

As cohorts combining donor genotypes with single-cell profiles grow, statistical genetics and the single-cell ecosystem need shared infrastructure to reproducibly analyse such data. Single-cell analysis in Python has converged on AnnData and scanpy, while genetics frameworks such as Hail and sgkit scale to biobanks but have no cell axis. Standalone association testing and statistical genetics tools expect donor-matched single-cell data and genetics data in proprietary formats. Multi-assay frameworks such as MuData^7^ and Bioconductor’s MultiAssayExperiment^8^ synchronize multiple assays from the same cells or patients. However, they do not explicitly represent the hierarchy of cells, samples and donors, and genotypes and association testing remain the domain of separate tools. The studies above each built their own pipeline, with genotypes, cells and donor covariates distributed across separate files, and tedious manual integration at every step (Supplementary Table S1).

*cellink* is a framework for single-cell genetics that addresses these problems with a coherent file format, fast access, and one interface to downstream genetic analyses. Its foundation is *HiData* (*Hierarchical Data*; Fig. 1a), which pairs a donor-level AnnData holding the genotypes with a single-cell AnnData or MuData and uses the donor identifier as their shared index. Filtering either side propagates to the other: selecting a cell type removes donors left without cells, and subsetting donors by genotype quality control, ancestry or treatment removes their cells (Fig. 1b). Donor-level covariates such as genetic principal components, sex, and kinship are stored with the genotypes, while cell-level metadata stays with the cells. Pseudobulk aggregation returns a donor-by-gene matrix already aligned to the genotypes, so every downstream test starts from matched donors by construction. This removes a major drawback of custom pipelines, in which a filter applied to one file but not the other silently results in donor mismatch. Genotypes are imported from PLINK1, PLINK2 or VCF (via vcf2zarr^9^) as a donors × variants matrix of hard calls or imputed dosages with variant annotations (chromosome, position, alleles). *cellink* automatically validates variant annotations (Supplementary Table S2).

**Figure 1.**
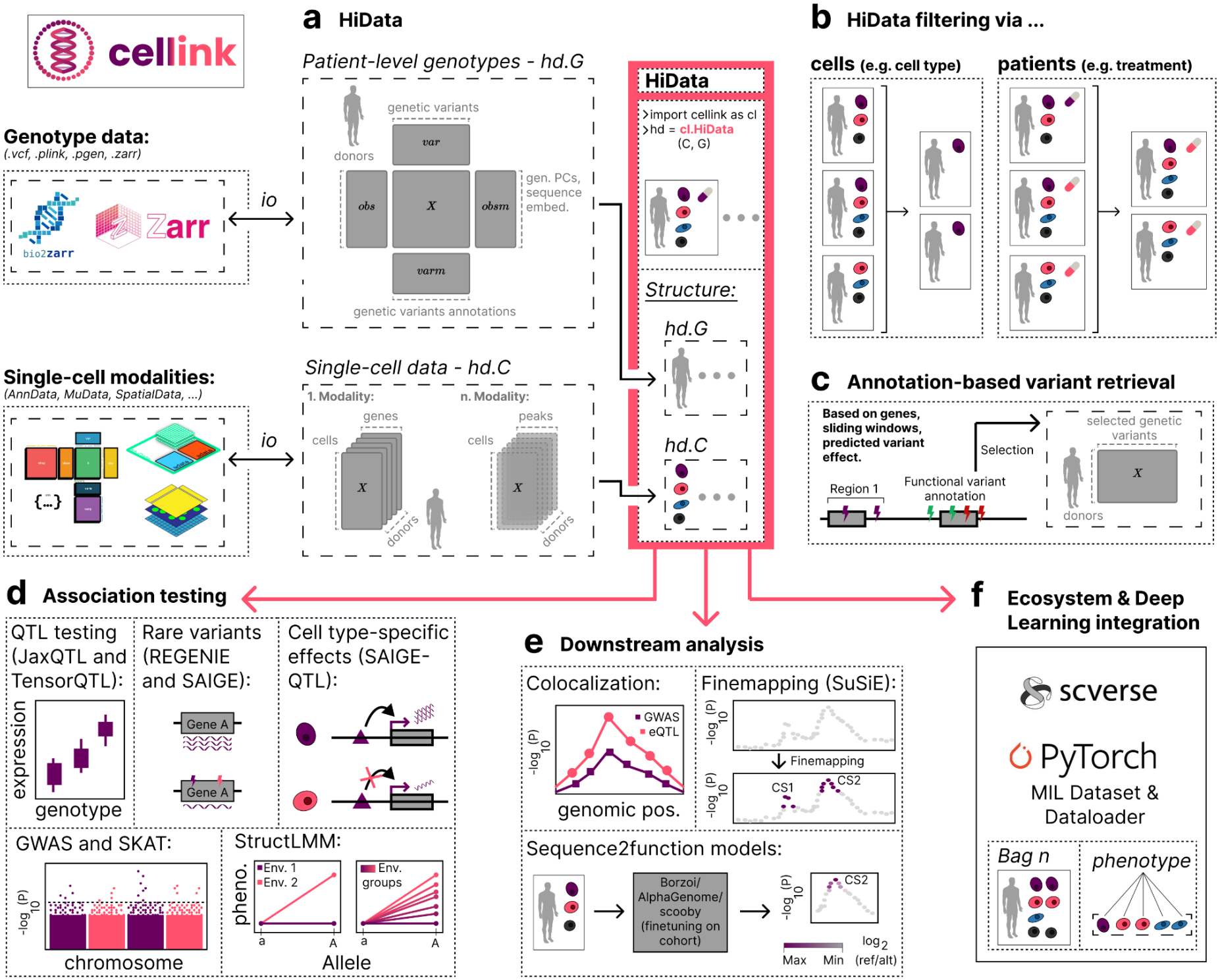
The *cellink* toolbox enables association of genotype to single-cell data. **(a)** *HiData* can hold a genotype AnnData, with variant metadata (chromosome, position, alleles) and donor-level genetic PCs, and a single-cell AnnData or MuData object. *HiData* matches and keeps the modalities in sync at the donor level. Genotypes are importable from VCF or PLINK. **(b)** *HiData* filtering by cells (e.g., cell type) or by patients (e.g., treatment), while keeping the modalities synchronized. **(c)** Annotation-based variant retrieval within *cellink*: select the genetic variants inside a defined region (e.g. a gene body or sliding window). *cellink* supports **(d)** association testing directly from *HiData*: pseudobulk QTL mapping (tensorQTL), rare-variant burden testing, and single-cell QTL mapping (SAIGE-QTL), GWAS, SKAT, and StructLMM. **(e)** *cellink* further enables downstream analysis such as colocalization, fine-mapping (SuSiE), and variant scoring via sequence2function models, and **(f)** integrates with the wider scverse ecosystem, including fast data loading through annbatch^1^. *HiData*’s *MILDataset* feeds the paired data directly into GPU-accelerated PyTorch dataloaders for deep-learning training.

*cellink* enables running an end-to-end genetic analysis workflow: (i) retrieval and annotation of variants by region (Fig. 1c) for pseudobulk and single-cell association testing of common and rare variants (tensorQTL^10^, SAIGE-QTL^11^ and burden tests, among others; Fig. 1d), (ii) fine-mapping (SuSiE^12^), colocalization (coloc^13^) and sequence-model scoring of fine-mapped candidates (Fig. 1e), and (iii) heritability and cell-type enrichment of GWAS signal, with (S-LDSC^14^, MAGMA^15^) or without genotypes (scDRS^16^, seismic^17^). Beyond classical statistical genetics, a *MILDataset* feeds the paired data into PyTorch dataloaders for deep-learning models, and AnnData-native scverse packages such as annbatch^1^ operate on its components directly (Fig. 1f). *cellink* provides a low entry barrier: public datasets such as OneK1K and 1000 Genomes are downloaded, validated and assembled into ready-to-use objects with one function call. Harmonized GWAS Catalog, PGS Catalog and eQTL Catalog summary statistics are fetched directly.

*HiData* objects are stored as one Zarr¹⁰ container, an open, self-describing format that supports FAIR (findable, accessible, interoperable, reusable) sharing of paired data¹¹. Many analyses read the genotypes of only some donors, such as those of one cell type, cohort or training batch. *HiData* therefore stores two bits per genotype and unpacks only the requested donors, reading 50 random donors 3.8-fold faster than the fastest of seven established genetics-data libraries and 17.8-fold faster than sgkit rechunked for donor access, while reading variants within 1.9-fold of the fastest library (Fig. 2a; Supplementary Note 1, Supplementary Table S3). Genotypes and cells share the same Zarr and Dask backend for lazy, chunked access, so data larger than memory are processed chunk by chunk. The 46 billion genome-wide UK Biobank genotype calls need 48.6 GB in memory but 2.2 GB chunk by chunk (Fig. 2b). *HiData* itself is not specific to genetics. It is a multi-scale container with a group, an optional subgroup and a cell level, each a standard scverse object (AnnData, MuData, or SpatialData; Supplementary Fig. S1). A group can be any unit of cells, such as a patient sampled at several time points with an electronic health record, a gene targeted by several guides in a CRISPR screen, or a compound tested at several doses. Over twenty end-to-end tutorials in the extensive online documentation of *cellink* and *HiData* guide users from initial concepts to advanced genetic analyses.

**Figure 2.**
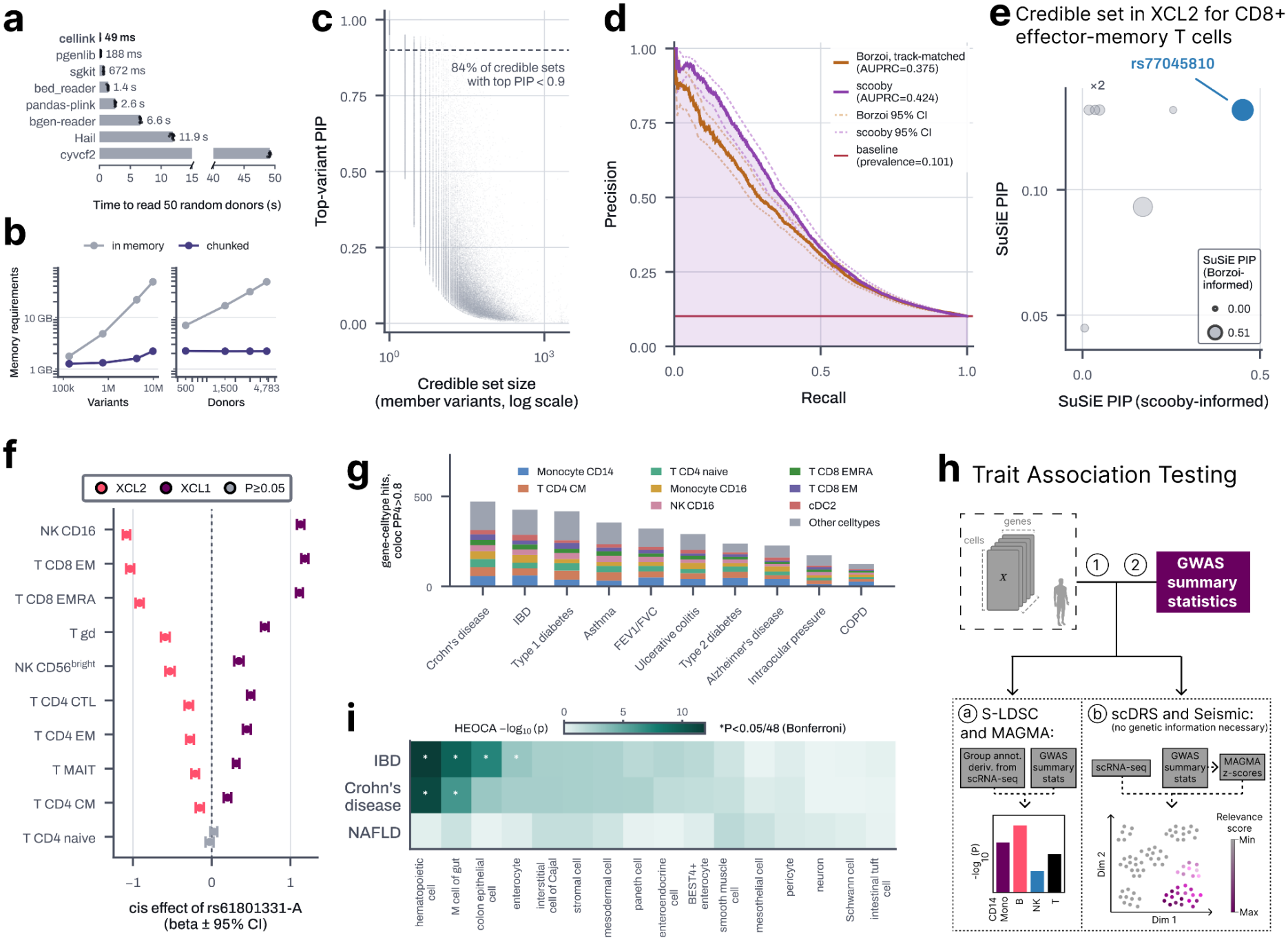
cellink enables scalable, integrated single-cell genetic analyses at biobank scale. (a–b) Faster genotype access with lower memory requirements. (**a**) Time to read 50 random donors from UK Biobank chromosome 21 genotypes (4,783 donors × 134,987 variants) with *cellink* and seven established genetic data libraries; bars, median; whiskers, median absolute deviation; dots, 10 cold-cache trials (Methods; Supplementary Table S3; Supplementary Note 1). (**b**) Out-of-core access. Peak memory to load the genotype fully into memory or chunk by chunk (chunks of 4,783 donors × 1,024 variants), against the number of variants (4,783 donors) and of donors (9,714,572 variants) of the UK Biobank genotypes; median of 3 trials (Methods). **(c–f) Integrated statistical genetics and sequence models support variant interpretation.** (**c**) Top-variant PIP vs. credible-set size for every fine-mapped credible set. 84% of 90,512 credible sets have no variant with PIP ≥0.9 (dashed line). (**d**) Precision-recall curve for scooby |log2FC| as a classifier separating high-confidence (PIP>0.9) credible-set members from TraitGym-matched controls (AUPRC=0.424), compared to track-matched Borzoi (AUPRC=0.375) (Methods). **(e)** SuSiE PIP for *XCL2*’s 7 scored candidates vs. the scooby-informed SuSIE PIP for CD8+ effector-memory T cells. Flat-prior SuSiE assigns five SNPs an equal PIP, while scooby-informed SuSiE prioritizes rs77045810, highlighted in blue. Borzoi-informed SuSiE PIP is encoded as dot size. **(f)** rs61801331’s cis effect on *XCL1* and *XCL2* (tensorQTL beta ± 95% CI per A allele) across the 10 UK Biobank (European ancestry) cell types testing both genes; grey, P≥0.05 (Methods). **(g–i) Integrated disease-genetics analyses identify disease-relevant genes and cell types.** (**g**) Genome-wide colocalization of UK Biobank (European ancestry) eQTLs with GWAS of 24 traits, restricted to colocalizations (PP4>0.8) where the gene has a genome-wide significant cis-eQTL (P<5×10−8) in the same cell type: gene–cell type hits for the ten traits with most colocalizing genes, stacked by cell type. Crohn’s disease and IBD are the strongest and most consistent (Methods). (**h**) *cellink*’s genotype-free, atlas-based GWAS enrichment pipeline (scDRS, seismic, and three S-LDSC annotation flavors, Cauchy-combined per cell type), schematic. (**i**) Combined p-values for IBD and Crohn’s disease and the negative control NAFLD across the 16 intestinal cell types of the HEOCA; asterisks, Bonferroni P<0.05/48 (Methods).

We illustrate three complementary capabilities of *cellink*: (i) large-scale eQTL discovery and fine-mapping, (ii) sequence-model-assisted variant prioritization and biological interpretation, and (iii) integration with disease genetics through colocalization and cell-type enrichment. For these analyses, we use three cohorts from the CARDINAL study^18^ (UK Biobank (European ancestry, n=4,381); Genes & Health (Pakistani, n=497); Genes & Health (Bangladeshi, n=728) and reproduce the results in OneK1K^3^ (n=981). *cellink*’s *cis*-eQTL pipeline (tensorQTL^10^) called 14,019 eGenes (ACAT q<=0.05) in UK Biobank (European ancestry) and 9,519 in the Genes & Health meta-analysis. SuSiE^12^ fine-mapping produced 90,512 credible sets across 10,599 genome-wide-significant genes. Many resolve to a single confident variant, but as credible sets grow larger, posterior inclusion probability (PIP) is increasingly spread across several variants, leaving a substantial fraction unresolved (Fig. 2c).

We next demonstrate how *cellink* integrates sequence2function models with statistical fine-mapping to improve variant prioritization. Building on recent work using sequence models to distinguish variants unresolved by statistical fine-mapping^19,20^, we use Borzoi^21^ and scooby^22^. Scooby is a single-cell extension of Borzoi, fine-tuned via *cellink* on the UK Biobank CARDINAL donors. Conditioned on a per-cell embedding, *cellink* allows training scooby directly from *HiData*’s single-cell object. Scooby’s cohort-adapted, cell-type-resolved predictions show a significant magnitude-correlation advantage over Borzoi’s track-matched output against observed eQTL effect sizes (mean r=0.300 vs. 0.212 across 19 UK Biobank cell types, Wilcoxon signed-rank test, P=0.0033; Supplementary Fig. S2b; Methods). In classifying variants with PIP>0.9 against controls matched as in TraitGym^23^, scooby also scores significantly higher than Borzoi (AUPRC 0.424 vs. 0.375, P=8.5×10⁻¹⁰ (two-sided z-test on the AUPRC difference, 2,000 gene-level bootstrap resamples); Fig. 2d; Methods).

We use the XCL1/XCL2 locus to illustrate how *cellink* enables the integrated characterization of multiple regulatory signals, from following up a well-resolved eQTL to prioritizing variants at unresolved signals and comparing their associations with the two paralogous genes. *XCL2*’s lead eQTL, rs61801331, is fully resolved (PIP=1.0) in CD16+ NK cells, CD8+ effector-memory T cells, and γδ T cells (Supplementary Fig. S3a–c). In support of this, scoring *XCL2*’s *cis*-window with scooby via *cellink* (717 variants; Methods) ranks rs61801331 1st (max|log2FC|=0.926; Methods). The variant replicates as a *cis*-eQTL in GTEx (Open Targets catalog) and in the rerun of the same association testing pipeline using *cellink* on OneK1K single-cell data (Methods). Scanning rs61801331 against all 22,327 genes genome-wide for a *trans* effect in UK Biobank-European (Methods), ZFP41 is its single strongest target (nominal P=1.29×10⁻⁶, Bonferroni-adjusted P=0.029 across the 22,327 genes; Supplementary Fig. S3d).

*XCL2* also carries credible sets that remain unresolved after fine-mapping with a flat prior; we take CD8^+^ effector-memory T cells as our example (Methods). *cellink*’s SuSiE fine-mapping returns a credible set in which five SNPs carry identical genotypes in all donors and therefore share an identical PIP of 0.132, so the genotype data alone cannot distinguish them. Using scooby’s or Borzoi’s predictions as the SuSiE prior^19^ breaks this tie in favor of rs77045810 (PIP 0.451 scooby-informed, 0.508 Borzoi-informed; Methods). AlphaGenome also ranks the same variant first (Fig. 2e; Methods). The eQTL (P=3.7×10⁻⁷²) replicates via the same association testing pipeline as run by *cellink* for the UK Biobank data in both Genes & Health cohorts (P=3.8×10⁻⁸, P=2,2×10⁻⁶) and OneK1K (P=6,4×10⁻⁵). The variant also sits within a replicated CD8⁺ T-cell promoter-proximal chromatin domain (H3K4me3 and DNase-seq accessibility; Methods). A second, independent set of 4 genotype-identical variants (0.198 among 9 candidates) is resolved the same way onto rs145612363 (0.688 scooby-informed, 0.452 Borzoi-informed). This variant is also ranked first by AlphaGenome and is located within a replicated CD8⁺ T-cell H3K4me3/DNase-seq domain (Supplementary Fig. S3f; Methods).

rs61801331 also associates with *XCL1*, which is *XCL2*’s near-identical, inverted paralog. Both are ligands for XCR1, the cross-presenting dendritic-cell receptor^24–26^. The variant raises the expression of *XCL1* and lowers *XCL2*, both P<0.05 in 9 of the 10 cell types in which both genes were tested (Fig. 2f), replicating in both Genes & Health cohorts, OneK1K and GTEx^27^. The effect persists in reads whose paralog assignment has been controlled for the genotype (Supplementary Fig. S3i). rs77045810 and rs145612363, by contrast, act on *XCL2* independently of rs61801331, and their weaker *XCL1* associations are accounted for by *XCL1*’s eQTLs (Supplementary Fig. S3h). Expression divergence between duplicated genes is well documented^28–30^ (Supplementary Note 2).

Finally, we demonstrate how *cellink* connects disease-associated genetic signals to genes and cell types through GWAS colocalization and genotype-free cell-type enrichment. We ran genome-wide Bayesian colocalization (PP4)^13^ via *cellink*’s Python implementation of the coloc’s approximate Bayes factor (ABF) method. We tested every gene’s *cis* window in UK Biobank (European ancestry) against GWAS of 24 traits and kept colocalizations (PP4>0.8) where the gene also has a genome-wide significant cis-eQTL (P<5×10⁻⁸) in the same cell type (Methods), identifying 1,134 colocalizing genes. Inflammatory bowel disease (IBD) and Crohn’s disease are the strongest by the gene count (Fig. 2g; Methods), consistent with their immune component. A complementary approach to colocalization is GWAS enrichment on healthy scRNA-seq datasets, testing whether a trait’s polygenic architecture (from GWAS summary statistics) is enriched in particular cell types. eQTL cohorts have grown in depth and single-cell atlases in breadth. The former profile many individuals across a range of tissues, while the latter, such as the integrated Human Cell Atlas references for lung^31^, brain^32^, and pancreas^33^, cover far more tissues and disease states at cellular resolution.

IBD’s biology spans both, an immune component visible in our PBMC eQTLs and a gut-epithelial component that needs a tissue-resolved atlas. A recent single-cell disease-eQTL map of intestinal biopsies and blood from 421 individuals provides an independent reference for both IBD and Crohn’s disease^4^. Applied to the 16 intestinal cell types of the Human Endoderm-derived Organoid Cell Atlas (HEOCA)^34^, cellink’s genotype-free enrichment (scDRS^16^, seismic^17^ and S-LDSC^14^, Cauchy-combined per cell type^35^; Bonferroni P<0.05/48 across 16 cell types and 3 traits; Methods; Fig. 2h,i) nominates hematopoietic cells (IBD P=1.2×10^-12^, Crohn’s disease P=7.4×10^-12^) and gut M cells (IBD P=3.7×10⁻¹⁰, Crohn’s disease P=7.8×10⁻⁷), consistent with their role in intestinal antigen surveillance^36^. For IBD, which includes ulcerative colitis, it nominates colon epithelial cells (P=5.5×10^-8^) and enterocytes (P=9.1×10^-4^). Without genotypes, this recovers two of the three effector compartments of the tissue disease-eQTL map^4^. The atlas’s hematopoietic cells are monocyte-like (CCR2, FCGR1A, MARCO) and express NOD2 and IRGM, in line with monocytes and macrophages implicated in Crohn’s disease^37^, and its colon epithelial cells correspond to colonocytes. T and innate lymphoid cells, the third compartment, are absent from organoids. NAFLD, a metabolic trait with no established gut or immune mechanism, has no significant cell type (Fig. 2i).

We introduce *HiData*, a multi-scale container that links groups such as donors, subgroups such as samples, and cells, and *cellink*, a framework for single-cell genetics workflows. With *HiData* as the sole data backend, the same eQTL and fine-mapping pipeline ran unmodified on four cohorts. *cellink* enables a streamlined analysis, which does not require adaptation of the analysis code across cohorts or development of custom functions for data preparation. The *XCL1*/*XCL2* vignette, colocalization and cell-atlas enrichment analysis alone touch 27 distinct *cellink* entry points, together replacing the equivalent of over 1,350 lines of data-preparation code (Supplementary Table S5).

Beyond this vignette, *cellink* and the *HiData* have been used in population-scale immune-eQTL mapping^18^, rare variant burden testing^38^, genotype-transcriptome transfer learning^39^, and GWAS colocalization in a pancreas cell atlas^33^, where they likewise replace study-specific data-preparation code. *HiData* is further utilized in patpy^40^ as a multi-scale container for both single-cell data and sample representations. Through annbatch^1^, *cellink* can also feed genotype data into deep learning architectures with the same AnnData conventions used across scverse^41^. Looking towards the future, while single-cell eQTL methods have so far been developed and applied mostly in blood and disease cohorts, *cellink* will integrate specialized methods for other tissues, chemistries and cohort designs as they emerge (Supplementary Note 3). As paired donor genotype and single-cell cohorts continue to grow, we expect *cellink*’s efficient, user-friendly and extensible architecture to enable the next generation of single-cell genetics methods.

## Methods

### The *cellink* framework

*cellink* comprises a core Python package (importable as *cellink*) with submodules for I/O (*cellink.io*), plotting (*cellink.pl*), tools/annotation (*cellink.tl*), association testing (*cellink.at*), and a resources submodule (*cellink.resources*) that downloads, checksums, and assembles fully public paired genotype/single-cell datasets directly into a ready-to-use *HiData*: *get_onek1k()* (genotypes and phenotype metadata from Zenodo record 7619796, expression from CZI CellxGene, with kinship and genetic PCs computed), a *get_dummy_onek1k()* ∼100-fold subset for quick experimentation, and *get_1000genomes()*/*get_1000genomes_grch38()*. The same submodule also fetches summary statistics directly from the GWAS Catalog, PGS Catalog, and eQTL Catalog APIs (*get_gwas_catalog_study_summary_stats()*, with build harmonization built in, plus per-study/per-gene lookups; *get_pgs_catalog_scores()*; *get_eqtl_catalog_datasets()*. The submodule also provides 1000 Genomes-based LD reference-panel utilities for S-LDSC and ancestry matching (*get_1000genomes_ld_scores()*, *get_1000genomes_ld_weights()*, *get_1000genomes_plink_files()*, *check_ancestry_match()*). *cellink* stores genotypes as 2-bit hard calls or 32-bit imputed dosages and converts dosages to hard calls only with a PLINK-style hard-call threshold (default 0.1 on export, as in PLINK2). Records with several ALT alleles are split on import into one biallelic record per ALT allele, as done by bcftools, and *cellink.pp.multiallelic* sites marks multi-allelic sites for filtering (<u>cellink-docs.readthedocs.io/en/latest/genotypes.htm</u>l). The torch-compatible *MILDataset* and a multiple-instance learning model (*GroupMILModel*) are provided by *HiData* (<u>hidata.ml</u>). *cellink* requires Python >=3.12 and is tested on 3.12-3.14, built with the scverse^41^ cookiecutter template and compatible with its ecosystem, licensed under the Apache License 2.0, with unit tests and pre-commit checks enforced in continuous integration. Documentation is hosted at <u>cellink-docs.readthedocs.io</u> and <u>hidata.readthedocs.io</u>; installation instructions, tutorials, and a sample-data walkthrough are linked from there directly (<u>cellink-docs.readthedocs.io/en/latest/installation.html</u>, <u>cellink-docs.readthedocs.io/en/latest/tutorials/index.html</u>, <u>hidata.readthedocs.io/en/latest/installation.html</u> and <u>hidata.readthedocs.io/en/latest/tutorials/index.html</u>). The documentation also includes a contribution guide for researchers interested in participating in the framework’s design and development. Source code, issue tracking, and releases are at <u>github.com/theislab/cellink</u> and https://github.com/theislab/hidata. Users can reach out to the core development team via that issue tracker.

### *cellink* framework dependencies

Core dependencies include anndata, mudata/muon, scanpy^42^, zarr^43^, dask, xarray, pandas, pandas-plink, and scikit-learn. Optional dependencies groups add formulaic (backing the formula-string resolver *cellink.at.GWAS* and *Skat* share); pgen (pgenlib) and sgkit/bio2zarr (*datasets*) support for genotype I/O; rare-variant association tooling (*rvat*); and a scooby^22^/Borzoi^21^ extra (*enformer-pytorch*, *borzoi-pytorch*) for sequence-model scoring.

### Software benchmark

*cellink* was benchmarked against seven genetics-data libraries, covering every major genotype format in current use, on UKBB chromosome 21 genotype data (4,783 donors × 134,987 variants, dosage MAF≥1%)), across four access patterns: a single variant, a single donor, 50 random variants, and 50 random donors. Each trial ran in a fresh process after the files were evicted from the page cache and timed the read after the file was opened, with libraries interleaved within each trial, in one job holding 16 cores (Intel Xeon Gold 6242) and reading from Lustre storage. Random-donor access is *HiData*’s design target and the dominant pattern in practice. Full methodology and benchmark results are provided in Supplementary Note 1 and Supplementary Table S3.

### Out-of-core genotype access

The genome-wide UK Biobank genotypes (4,783 donors, the raw genotyped set of the software benchmark, × 9,714,572 autosomal variants with dosage MAF≥1%) and their subsets of chromosome 21, chromosome 1 and chromosomes 1–6 were written to *cellink*’s 2-bit Zarr store in chunks of all donors × 1,024 variants. In a fresh process per trial, with the store evicted from the page cache, we computed the allele frequency of every variant either from the matrix read fully into memory or chunk by chunk from *cellink*’s lazy loading function. Memory is the kernel’s peak resident set of the process, with the variant identifiers but no other variant annotations loaded; 4 threads, 3 trials each, read from shared Lustre storage.

### Cohorts and genotype data

Three CARDINAL cohorts were used, and OneK1K^3^ served as a fourth, publicly available replication cohort: UK Biobank (European ancestry, n=4,381 donors, 6,628,971 single cells across 31 annotated cell types, 23 with at least 100 donors after the ≥10-cells-per-type QC gate; Supplementary Fig. S2a)^44^, and Genes & Health (Pakistani, n=497 donors, 866,440 single cells across 30 cell types, 19 retained) and Genes & Health (Bangladeshi, n=728 donors, 1,339,608 single cells across 30 cell types, 20 retained), both drawn from Genes & Health^45^. Of the 4,452 UK Biobank donors of PANE-inferred European ancestry in the CARDINAL flagship, we included the 4,381 whose ancestry was confirmed against their UK Biobank record. Genotypes were converted from PLINK2 PGEN into *HiData* via *cellink*. Calls lacking a hard call (0.02% in Genes & Health, none in UK Biobank) were assigned the nearest genotype based on imputed dosage (hard-call threshold 0.5). Genotypes were paired with each cohort’s single-cell data, matched on donor identifiers; single-cell preprocessing and annotation followed the CARDINAL flagship study^18^. We stored multi-allelic sites as biallelic records sharing a position (3,991 sites with 8,002 records in UK Biobank; 930 sites with 1,860 records in Genes & Health), and each record was tested as its ALT allele against all other alleles.

### *cis*-eQTL mapping

Pseudobulk expression per (cohort, cell type) was inverse rank-normal transformed per gene, then nominal *cis*-eQTL scans were run via *cellink*’s tensorQTL^10^ wrapper with these settings: a cis window of ±1 Mb around the gene’s start and end, all variants with MAF≥1% among the cohort’s genotyped donors, and 20 genetic principal components, plus sex for UK Biobank (sex was not available for Genes & Health). For each gene and cell type, the nominal p-values of all cis variants were combined by ACAT^35^. Storey q-values were computed across all gene–cell type pairs of a cohort, and genes with q≤0.05 in at least one cell type were called eGenes (Main). For Genes & Health, ancestry-specific (Pakistani, Bangladeshi) nominal association statistics were first combined by inverse-variance-weighted fixed-effects meta-analysis in the 19 cell types retained in both, matched on (gene, variant), before this ACAT/q-value step. P values of individual variant–gene tests are reported as nominal values unless stated otherwise.

### Fine-mapping

Credible sets were computed with SuSiE^12^ (L<=10 independent causal signals per gene), run through *cellink*’s tensorQTL wrapper in its *cis_susie* mode, with the settings of the nominal scan and an additional in-sample MAF threshold of max(0.1%, 5/n donors). Fine-mapping was run for every gene reaching a per-(cohort, cell type) best-variant nominal *cis*-eQTL P<5×10⁻⁸. LD (r^2^, n=4,369 UK Biobank (European ancestry) donors) between the three identified loci was low. rs61801331 vs. rs77045810, r^2^=0.0174; vs. rs145612363, r^2^=0.0009; rs77045810 vs. rs145612363, r^2^=0.0029.

### Sequence-model scoring

Using scooby^22^, we finetuned Borzoi^21^ on 4,648 CARDINAL UK Biobank donors from 540 of 554 demultiplexed sequencing pools (14 pools, each containing one donor without any assigned reads, were excluded. This is a broader, not ancestry-confirmed set than the 4,381-donor eQTL cohort. We stopped training early after 10 epochs at convergence rather than the 40 epochs used for fine tuning on OneK1K. The per-cell embedding scooby conditions on was built directly from *HiData*’s single-cell object (*cellink.tl.external.build_scooby_embedding_scpoli*), following scooby’s published procedure for the released OneK1K checkpoint. The rs77045810 and rs145612363 ties’ candidates were also independently scored with Borzoi^21^ and AlphaGenome^46^ (GeneMaskLFCScorer, RNA-seq output, default 1Mb context). Allele orientation, exon-bin indices, and the scooby/Borzoi forward pass are resolved through the software package *embpy* (Code Availability). Within each credible set, the member with the largest |log2FC| is considered scooby’s top-scoring pick and compared against SuSiE’s top-PIP variant(s) (Supplementary Fig. S3c).

Positives and controls follow TraitGym^23^. Positives are credible-set members with PIP>0.9 in the 20 cell types with a matched Borzoi track. Coding and splice variants (n=1,011), variants without a Pan-UKB LD score (n=144) and one positive with too few candidate controls are excluded, leaving 7,724 across 2,747 genes. Candidate controls have PIP<0.01 for every fine-mapped gene in every cell type, lie outside all credible sets and within 95 kb of the nearest gene’s exons. Within each cell type and consequence class (Ensembl VEP 109, refined by ENCODE cCREs), each positive is matched per chromosome to its nine nearest unused candidates on allele frequency, LD score (Pan-UKB, European) and distance to the nearest protein-coding TSS. This results in 68,423 scored controls (AUPRC by chance, 0.101).

### Cell-type expression specificity

*XCL2*’s mean pseudobulk expression across 31 profiled UK Biobank (European ancestry) cell types was used to compute Yanai’s tissue-specificity index specificity index, taken across cell types instead of tissues (tau = sum_i(1 - x_i/max(x)) / (N-1); 0=uniform, 1=perfectly one-cell-type-specific)^47^.

### Selection of *XCL2* as the example

Three criteria were fixed before ranking eGenes: a genuinely unresolved, cell-type-specific *cis*-eQTL tie (SuSiE top-PIP in [0.1,0.5], ≥2 candidates tied at that top PIP, ≥5 total, MHC/chr17q21.31 excluded); a nominal *trans* association (P<10⁻⁵) of the locus’s separately resolved variant in our genome-wide *trans* scan; and a near-identical paralog (≥70% exon identity within 200kb) with its reciprocal *cis*-effect from the same tied candidates, tested in the credible set’s matched cell type. Averaging each gene’s percentile on tau^47^ (cell-type expression specificity), the paralog reciprocal-effect P-value, and the trans P-value ranks *XCL2*’s rs77045810 tie (CD8^+^ effector-memory T cells) 1st of 44, with the rs145612363 tie 2nd. *XCL1* has no hard-to-resolve credible set of its own, so it doesn’t enter this ranking, but is tested directly as the paralog that *XCL2*’s resolved variants act on. We report *XCL1* as a structurally parallel case (identical resolved eQTL, identical trans target, no literature association either).

### Prior-informed fine-mapping

We follow Sniff^19^ (sequence-model-derived variant scores as an informative SuSiE prior), with two differences. Sniff calibrates each functional annotation’s weight per GWAS trait via S-LDSC, which we omit. Rather than pooling Borzoi’s full track set into a single score, we use each model’s cell-type-matched output directly as the per-variant prior weight. We utilize scooby’s prediction for the credible set’s discovery cell type, and Borzoi’s output for that same cell type, averaged over the RNA-seq tracks of the matched biosample (for CD8⁺ effector-memory T cells, three ENCODE tracks of CD8⁺ αβ memory T cells).

### Chromatin and regulatory annotation

Candidate *cis*-regulatory element and GeneHancer/CAGE promoter-enhancer annotations were retrieved via FAVOR, and candidate cis-regulatory elements (cCREs) from the ENCODE cCRE track of the UCSC Genome Browser: rs145612363 sits 11bp outside the nearest cCRE (ENCODE EH38E1395516), with no GeneHancer/CAGE annotation. ChIP-Atlas^48^ was used to require replication across multiple independent ChIP-seq (H3K4me3) and DNase-seq experiments (GEO/ENCODE), not a single dataset: rs145612363 sits within a CD8^+^ T-cell H3K4me3 domain replicated across 15 of 31 ChIP-seq experiments (GEO GSE71952) and two independent DNase-seq footprints (ENCODE SRX213515, SRX204403), missed by H3K27ac-weighted cCRE/GeneHancer pipelines. rs77045810 overlaps a replicated CD8^+^ T-cell H3K4me3 domain (12 of 31 GSE71952 experiments) and both primary CD8^+^ T-cell DNase-seq experiments tested.

### Reciprocal-effect fractions and cross-cohort allele alignment

Instead of restricting to the 4 cell types passing the discovery-plus-fine-mapping threshold used for *XCL2*’s credible set analysis, the *XCL1*/*XCL2* reciprocal-effect test compared effect size estimates from tensorQTL’s *cis* eQTL mapping across 10 UK Biobank (European ancestry) cell types (Fig. 2f). OneK1K, re-analyzed with *cellink* against its *HiData* object, gives rs61801331 slopes of +0.106 (*XCL1*) and -0.116 (*XCL2*) per A allele, matching the UK Biobank/Genes & Health direction (*XCL1* +1.18, *XCL2* -1.04). OneK1K’s smaller slopes reflect a different scale, as OneK1K expression was rank-normal transformed per cell before donor-level testing rather than per donor. For the read-level control (Supplementary Note 2), the *XCL1*/*XCL2* reads CellRanger counted were re-extracted from each donor’s BAM and assigned to cell types by their QC’d barcodes. Per cell type, each donor’s count over its library size was rank-normal transformed and regressed on dosage with the tensorQTL covariates (sex, 20 genetic PCs), once for all counted reads and once for reads covering no common (allele frequency ≥1%) variant. Conditional tests added the gene’s other conditionally independent tensorQTL cis-eQTLs (in-sample MAF≥max(0.1%, 5/n)) in that cell type, excluding proxies of the tested variant (r²≥0.8).

This pattern also holds independently outside this study: rs61801331 is a significant bulk-tissue eQTL in GTEx^27^ for *XCL1* in 14/14 tissues (all positive NES, GTEx’s normalized effect-size statistic, whose sign gives the direction of effect) and for *XCL2* in 27 tissues (26/27 negative NES, the opposite direction), and Open Targets’ aggregated catalogue lists it as a QTL for *XCL1* in 16 studies and *XCL2* in 24, including OneK1K’s single-cell *XCL2* eQTLs in CD8+ TEM and gd T cells.

### Genome-wide colocalization scan

The 24 GRCh38-harmonised per-SNP GWAS Catalog summary statistics used in this study (accessions in Supplementary Table S4) were fetched directly via *cellink.resources.get_gwas_catalog_study_summary_stats()*, which performs the GRCh38 harmonization as part of the fetch. For each trait, we selected the largest available GWAS of European ancestry (Supplementary Table S4). For every gene and cell type of the UK Biobank (European ancestry) cohort, *cellink*’s coloc.abf implementation compared the tensorQTL nominal statistics of all cis variants with each GWAS (at least 100 shared variants; priors p1=p2=10^−4^, p12=10^−5^). GWAS variants with a standard error ≤0 were removed. Quantitative traits used the trait standard deviation estimated from the summary statistics (coloc’s sdY.est), binary traits, including COVID-19 severity, the case-control model; colorectal cancer, reported as odds ratios with 95% CIs, used beta=ln(OR) and SE=(ln CI_upper − ln CI_lower)/3.92. Colocalizations (PP4>0.8) were retained where the gene has a genome-wide significant cis-eQTL (top-variant nominal P<5×10^−8^) in the same cell type. These 49,719 gene–cell type pairs are a strict subset of the 76,136 pairs significant at ACAT q≤0.05 (eGene calling above). Restricting to the latter instead yields 1,520 colocalizing genes, with Crohn’s disease (222) and IBD (205) still leading. GWAS sample size varied strongly across the 24 traits (min=11,259 (IPF), max=1,388,342 (COVID-19 severity), σ≈385,274). Larger GWAS discover more genome-wide-significant loci and estimate effect sizes more precisely, both of which can raise a trait’s raw coloc hit count independent of true *cis*-regulatory enrichment. We verified that the leading traits by eGene-restricted hit count are not simply explained by GWAS sample size (Pearson r=-0.14, Spearman ρ=-0.10, both P>0.5).

### Cell-atlas enrichment

IBD and Crohn’s disease, the two leading coloc hits above, were carried forward to test against the HEOCA^34^. Their GWAS have 147 and 103 independent genome-wide significant loci (P<5×10^−8^, 500 kb windows). To analyse such data integrated across the whole transcriptome rather than at isolated genome-wide-significant loci (as in coloc), *cellink* implements three genotype-free cell-type enrichment methods: scDRS^16^, seismic^17^, and S-LDSC^14,49,50^ under three annotation flavors (a standard binary annotation, a continuous expression-specificity annotation, and LDSC-SED on sc-linker gene-program scores). Annotation LD scores were computed with ldsc on the 1000 Genomes Phase 3 European reference with a 1 cM window and no MAF filter, as for the baselineLD v2.2 model each cell type was tested against. Each cell-type annotation was tested jointly with an all-genes control annotation, as in LDSC-SEG, and MAGMA gene-level statistics, the input to scDRS and seismic, used a fixed random seed. These were run on all 40 profiled HEOCA cell types, so expression specificity (S-LDSC, seismic) and the scDRS cell scores are relative to the whole atlas; results are reported for its 16 intestinal cell types (≥90% of cells from intestine, ileum, colon or duodenum). The five p-values of each cell type were combined by the Cauchy combination test^35^, and a cell type was called significant at Bonferroni P<0.05/48 (16 cell types × 3 traits). NAFLD serves as the negative control: NAFLD’s biology is hepatocyte-intrinsic lipid storage, with no established pathway into gut epithelium or immune signaling. Paneth cells are not significant for any of the three traits, consistent with these methods testing broad, genome-wide-distributed cell-type specificity rather than single-gene mechanisms: the Crohn’s disease-associated autophagy genes NOD2, IRGM, and LRRK2^51^ are detected almost exclusively in hematopoietic cells in this atlas (7.6%, 2.8%, 15.2% of cells) and essentially never in Paneth cells (0%, 0%, 1.6%); this atlas is also organoid-derived, which may not fully recapitulate adult Paneth cell biology.

## Acknowledgements

We would like to acknowledge Philipp Angerer, Artur Szałata, Christopher Lance, Huwenbo Shi, and Pia Rautenstrauch for helpful discussions and feedback.

This research has been conducted using the UK Biobank Resource under application number 69938.

Genes & Health is/has recently been core-funded by Wellcome (WT102627, WT210561), the Medical Research Council (UK) (M009017, MR/X009777/1, MR/X009920/1), Higher Education Funding Council for England Catalyst, Barts Charity (845/1796), Health Data Research UK (for London substantive site), and research delivery support from the NHS National Institute for Health Research Clinical Research Network (North Thames). We acknowledge the support of the National Institute for Health and Care Research Barts Biomedical Research Centre (NIHR203330); a delivery partnership of Barts Health NHS Trust, Queen Mary University of London, St George’s University Hospitals NHS Foundation.

Trust and St George’s University of London. Genes & Health is/has recently been funded by Alnylam Pharmaceuticals, Genomics PLC; and a Life Sciences Industry Consortium of AstraZeneca PLC, Bristol-Myers Squibb Company, GlaxoSmithKline Research and Development Limited, Maze Therapeutics Inc, Merck Sharp & Dohme LLC, Novo Nordisk A/S, Pfizer Inc, Takeda Development Centre Americas Inc. We thank Social Action for Health, Centre of The Cell, members of our Community Advisory Group, and staff who have recruited and collected data from volunteers. We thank the NIHR National Biosample Centre (UK Biocentre), the Social Genetic & Developmental Psychiatry Centre (King’s College London), Wellcome Sanger Institute, and Broad Institute for sample processing, genotyping, sequencing and variant annotation. This work uses data provided by patients and collected by the NHS as part of their care and support. This research utilised Queen Mary University of London’s Apocrita HPC facility, supported by QMUL Research-IT, http://doi.org/10.5281/zenodo.438045. We thank: Barts Health NHS Trust, NHS Clinical Commissioning Groups (City and Hackney, Waltham Forest, Tower Hamlets, Newham, Redbridge, Havering, Barking and Dagenham), East London NHS Foundation Trust, Bradford Teaching Hospitals NHS Foundation Trust, Public Health England (especially David Wyllie), Discovery Data Service/Endeavour Health Charitable Trust (especially David Stables), Voror Health Technologies Ltd (especially Sophie Don), NHS England (for what was NHS Digital) - for GDPR-compliant data sharing backed by individual written informed consent. A favourable ethical opinion for the main Genes & Health research study was granted by NRES Committee London - South East (reference 14/LO/1240) on 16 Sept 2014. Queen Mary University of London is the Sponsor, and Data Controller.

We thank all of the volunteers participating in UK Biobank and Genes & Health. L.A., E.H., A.N., and A.A. were supported by the Helmholtz Association, as part of the joint research school Munich School for Data Science (MUDS). L.A. was supported by the Studienstiftung des deutschen Volkes (German Academic Scholarship Foundation). A.N. was supported by CZI through the AI Residency Program. F.P.C. was funded by the Free State of Bavaria’s Hightech Agenda through the Institute of AI for Health (AIH). F.J.T and E.R. were funded by the European Union (ERC, DeepCell - 101054957).

## Author Contributions

L.A., J.P.E., E.H. and F.J.T. conceived the initial concept with support from F.P.C. L.A., J.P.E., E.H. implemented the *cellink* and *HiData* package with support from A.N., A.A., M.M., L.C., G.P., E.R., I.G. and S.Ö. J.P.E. and A.N. implemented the statistical genetics association functions in the *cellink* package. E.H. and M.M. implemented the variant annotation and rare variant testing functionalities in the *cellink* package. L.A. conducted the experiments and performed data analysis with support from J.P.E. and E.H. B.C., O.S., J.G., D.A.vH., N.S. and E.G. supported the analysis and discussion of the results. L.A. wrote the manuscript with support from J.P.E., E.H., F.P.C., B.C. and F.J.T. All authors read, revised and approved the manuscript.

## CARDINAL Consortium

|  |  |
|---|---|
| Edoardo Giacopuzzi | Fondazione Human Technopole, Via Levi Montalcini 1, 20157 Milano, Italy |
| Olli Dufva | Wellcome Sanger Institute, Genome Campus, Hinxton, UK; Cambridge Stem Cell Institute, Jeffrey Cheah Biomedical Centre, Cambridge Biomedical Campus, University of Cambridge, Cambridge, UK |
| Alessandro Raveane | Fondazione Human Technopole, Via Levi Montalcini 1, 20157 Milano, Italy; Department of Biology and Biotechnology “L. Spallanzani”, University of Pavia, Pavia, Italy |
| Jan P. Engelmann | Institute of Computational Biology, Helmholtz Center Munich, Neuherberg, Germany; TUM School of Computation, Information and Technology, Technical University of Munich, Garching, Germany |
| Manuel Tardáguila Sancho | Fondazione Human Technopole, Via Levi Montalcini 1, 20157 Milano, Italy |
| Daniela Zanotti | Fondazione Human Technopole, Via Levi Montalcini 1, 20157 Milano, Italy; MOX, Department of Mathematics, Politecnico di Milano, Milan, Italy |
| Giuditta Clerici | Fondazione Human Technopole, Via Levi Montalcini 1, 20157 Milano, Italy; MOX, Department of Mathematics, Politecnico di Milano, Milan, Italy |
| Stephen Watt | Wellcome Sanger Institute, Genome Campus, Hinxton, UK |
| Matiss Ozols | Wellcome Sanger Institute, Genome Campus, Hinxton, UK; Division of Cell Matrix Biology & Regenerative Medicine, University of Manchester |
| Arianna Landini | Fondazione Human Technopole, Via Levi Montalcini 1, 20157 Milano, Italy |
| Paola Benaglio | Fondazione Human Technopole, Via Levi Montalcini 1, 20157 Milano, Italy |
| Lucas Arnoldt | Institute of Computational Biology, Helmholtz Center Munich, Neuherberg, Germany; TUM School of Life Sciences Weihenstephan, Technical University of Munich, Munich, Germany |
| Beatrice Costa | Fondazione Human Technopole, Via Levi Montalcini 1, 20157 Milano, Italy |
| Bruno Ariano | Fondazione Human Technopole, Via Levi Montalcini 1, 20157 Milano, Italy |
| Sodbo Sharapov | Fondazione Human Technopole, Via Levi Montalcini 1, 20157 Milano, Italy |
| Danai Vagiaki | European Molecular Biology Laboratory (EMBL), Heidelberg, Germany; Division of Computational Genomics and Systems Genetics, German Cancer Research Center (DKFZ), Heidelberg |
| Davide Bolognini | Fondazione Human Technopole, Via Levi Montalcini 1, 20157 Milano, Italy |
| Eva Holtkamp | Institute of Computational Biology, Helmholtz Center Munich, Neuherberg, Germany; TUM School of Computation, Information and Technology, Technical University of Munich, Garching, Germany |
| Shuang Li | Wellcome Sanger Institute, Genome Campus, Hinxton, UK; Cambridge Stem Cell Institute, Jeffrey Cheah Biomedical Centre, Cambridge Biomedical Campus, University of Cambridge, Cambridge, UK |
| Ruth Eberhardt | Wellcome Sanger Institute, Genome Campus, Hinxton, UK |
| Andrea Senacheribbe | Division of Computational Genomics and Systems Genetics, German Cancer Research Center (DKFZ), Heidelberg |
| Andrei Cristea | Fondazione Human Technopole, Via Levi Montalcini 1, 20157 Milano, Italy |
| Emanuele Saitto | Fondazione Human Technopole, Via Levi Montalcini 1, 20157 Milano, Italy; MOX, Department of Mathematics, Politecnico di Milano, Milan, Italy |
| Eljas Roellin | Institute of Computational Biology, Helmholtz Center Munich, Neuherberg, Germany; TUM School of Computation, Information and Technology, Technical University of Munich, Garching, Germany |
| Dominique Von Schiller | Wellcome Sanger Institute, Genome Campus, Hinxton, UK |
| Eve Coomber | Wellcome Sanger Institute, Genome Campus, Hinxton, UK |
| May Hu | Wellcome Sanger Institute, Genome Campus, Hinxton, UK |
| Gabriella Ivanova | Wellcome Sanger Institute, Genome Campus, Hinxton, UK |
| Fereshteh Torabi | Wellcome Sanger Institute, Genome Campus, Hinxton, UK |
| Nima Subasinghe | Wellcome Sanger Institute, Genome Campus, Hinxton, UK |
| Laura Durrant | Wellcome Sanger Institute, Genome Campus, Hinxton, UK |
| Vahid Shariati | Fondazione Human Technopole, Via Levi Montalcini 1, 20157 Milano, Italy |
| Chiara Chiereghin | Fondazione Human Technopole, Via Levi Montalcini 1, 20157 Milano, Italy |
| Michela Colombo | Fondazione Human Technopole, Via Levi Montalcini 1, 20157 Milano, Italy |
| Ilaria Gori | Fondazione Human Technopole, Via Levi Montalcini 1, 20157 Milano, Italy |
| Federica Santonastaso | Fondazione Human Technopole, Via Levi Montalcini 1, 20157 Milano, Italy |
| Matilde I. Conte | Fondazione Human Technopole, Via Levi Montalcini 1, 20157 Milano, Italy |
| Cecilia Dominguez Conde | Fondazione Human Technopole, Via Levi Montalcini 1, 20157 Milano, Italy |
| Alice Giustacchini | Fondazione Human Technopole, Via Levi Montalcini 1, 20157 Milano, Italy |
| Nicole Staudt | Wellcome Sanger Institute, Genome Campus, Hinxton, UK |
| John Wright | Bradford Institute for Health Research, Bradford Teaching Hospitals NHS Foundation Trust, Bradford, United Kingdom |
| Richard Trembath | Faculty of Life Sciences and Medicine, King’s College London, London, UK |
| Carl A. Anderson | Wellcome Sanger Institute, Genome Campus, Hinxton, UK |
| Blagoje Soskic | Fondazione Human Technopole, Via Levi Montalcini 1, 20157 Milano, Italy |
| Craig A. Glastonbury | Fondazione Human Technopole, Via Levi Montalcini 1, 20157 Milano, Italy |
| Julien Gagneur | TUM School of Computation, Information and Technology, Technical University of Munich, Garching, Germany |
| Sarah Finer | Wolfson Institute of Population Health, Queen Mary University of London, London, UK |
| Brian Clarke | Division of Computational Genomics and Systems Genetics, German Cancer Research Center (DKFZ), Heidelberg |
| Francesco Paolo Casale | Fondazione Human Technopole, Via Levi Montalcini 1, 20157 Milano, Italy; TUM School of Computation, Information and Technology, Technical University of Munich, Garching, Germany; Institute of AI for Health, Helmholtz Zentrum München – German Research Center for Environmental Health, Neuherberg, Germany; Helmholtz Pioneer Campus, Helmholtz Zentrum München – German Research Center for Environmental Health, Neuherberg, Germany |
| Marc Jan Bonder | Division of Computational Genomics and Systems Genetics, German Cancer Research Center (DKFZ), Heidelberg; University Medical Center Groningen, Groningen, Netherlands |
| Fabian J. Theis | Wellcome Sanger Institute, Genome Campus, Hinxton, UK; Institute of Computational Biology, Helmholtz Center Munich, Neuherberg, Germany; TUM School of Computation, Information and Technology, Technical University of Munich, Garching, Germany; TUM School of Life Sciences Weihenstephan, Technical University of Munich, Munich, Germany |
| Fabiola Curion | Institute of Computational Biology, Helmholtz Center Munich, Neuherberg, Germany; TUM School of Computation, Information and Technology, Technical University of Munich, Garching, Germany |
| Vivek Iyer | Wellcome Sanger Institute, Genome Campus, Hinxton, UK |
| Oliver Stegle | Wellcome Sanger Institute, Genome Campus, Hinxton, UK; European Molecular Biology Laboratory (EMBL), Heidelberg, Germany; Division of Computational Genomics and Systems Genetics, German Cancer Research Center (DKFZ), Heidelberg |
| David A. van Heel | Blizard Institute, Queen Mary University of London, London, UK; Precision Healthcare University Research Institute, Queen Mary University of London, London, UK |
| Sarah A. Teichmann | Wellcome Sanger Institute, Genome Campus, Hinxton, UK; Cambridge Stem Cell Institute, Jeffrey Cheah Biomedical Centre, Cambridge Biomedical Campus, University of Cambridge, Cambridge, UK; CIFAR Macmillan Multi-scale Human Programme, CIFAR, Toronto, Canada; Department of Medicine, University of Cambridge, Cambridge, UK |
| Nicola Pirastu | Fondazione Human Technopole, Via Levi Montalcini 1, 20157 Milano, Italy |
| Nicole Soranzo | Fondazione Human Technopole, Via Levi Montalcini 1, 20157 Milano, Italy; Wellcome Sanger Institute, Genome Campus, Hinxton, UK; British Heart Foundation Centre of Research Excellence, Victor Phillip Dahdaleh Heart & Lung Research Institute, University of Cambridge, Cambridge, UK |

## Data Availability

The genotype and phenotype for the UKB cohort described in this study were obtained from the UK Biobank resource under approved application number 69938. These are available, together with raw and processed single-cell data, to bona fide researchers upon approved application to the UK Biobank Access Management System. The health and genetic data for the G&H cohort used in this study were obtained from the Genes & Health resource. These are available, together with raw and processed single-cell data, to registered researchers via the secure Genes & Health Trusted Research Environment following approval by the cohort’s data access committee. Unlike these two controlled-access demonstration cohorts, OneK1K, used throughout this study as an independent replication cohort, is fully public: *cellink.resources.get_onek1k()* downloads and checksums its genotype, phenotype, and expression data directly (Methods, "The *cellink* framework") and assembles it into a ready-to-use *HiData* object with no application required. The 1000 Genomes reference panel, and its LD scores and weights used for S-LDSC above, are equally public and are likewise fetched directly via *cellink.resources* (*get_1000genomes_plink_files()*, *get_1000genomes_ld_scores()*, *get_1000genomes_ld_weights()*).

## Code Availability

*cellink* is available at <u>github.com/theislab/cellink</u>, we have utilized version 0.3.0 for the presented analysis. *HiData* is available at https://github.com/theislab/hidata, we have utilized version 0.1.0 for the presented analysis. *embpy*, the sequence-model scoring wrapper used for scooby and Borzoi variant scoring, is available at <u>github.com/theislab/embpy</u>. All code, including the upstream pipeline scripts that build the *HiData* objects, fine-map the credible sets, score variants with scooby, and run the genotype-free cell-atlas enrichment described above, is provided at <u>github.com/theislab/cellink_reproducibility</u>.

