## Supplementary Information for "*cellink* bridges donor genotypes and single-cell profiles for end-to-end single-cell genetics"

#### Supplementary Figures

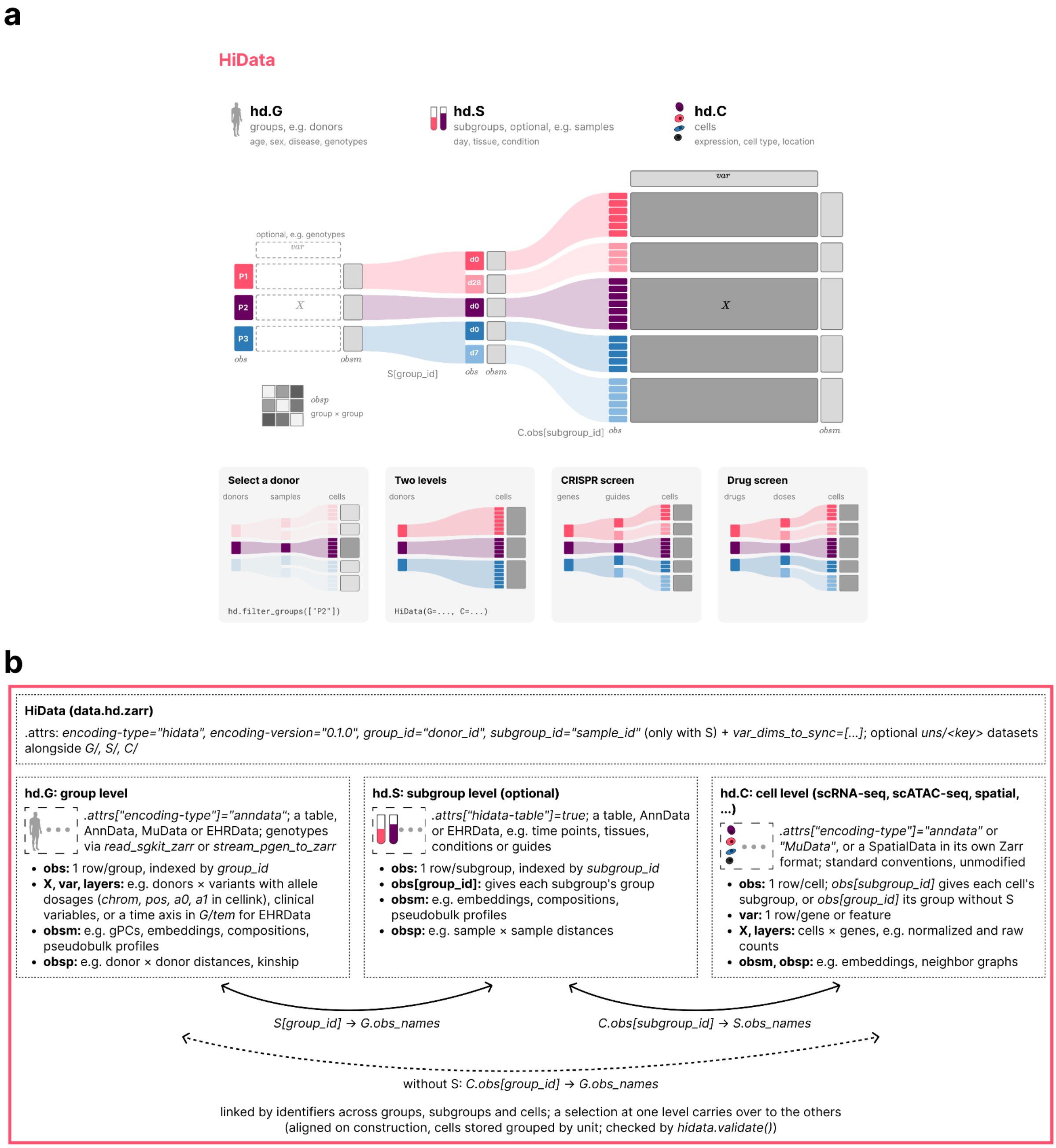



**Supplementary Figure 1 | *HiData* is a multi-scale container that links groups, subgroups and cells. (a)** Levels and uses. A *HiData* object links groups (G), optional subgroups (S) and cells (C): every subgroup is assigned to a group (*S[group_id]*) and every cell is assigned to a subgroup (*C.obs[subgroup_id]*), or to a group (*C.obs[group_id]*) when there is no subgroup level. A selection at one level carries over to the others. Group-aligned matrices in obsm and obsp hold, for example, genetic principal components, pseudobulk profiles or kinship. A group can be any unit of cells: a patient, with or without samples, a gene targeted by several guides in a CRISPR screen, or a compound tested at several doses. **(b)** Schematic of the *HiData* on-disk storage layout in Zarr. A *HiData* object is stored as a single Zarr container with one Zarr group per level (G/, S/ and C/), each a standard AnnData Zarr store (*X*, *obs*, *var*, *obsm*, *layers*, *uns*), or *MuData*, or *SpatialData* for spatial cells, paired by the identifiers in (a). The encoding type, encoding version and identifier columns are attributes of the container. In *cellink*, G holds the genotypes: G.var carries chrom, pos, a0 and a1 fields, whose presence and datatypes are enforced, and genotype dosage in G.X and per-call fields in G.layers/uns come from sgkit/VCF-Zarr or PLINK2-PGEN sources. Dask wraps each store for chunked, out-of-core access.

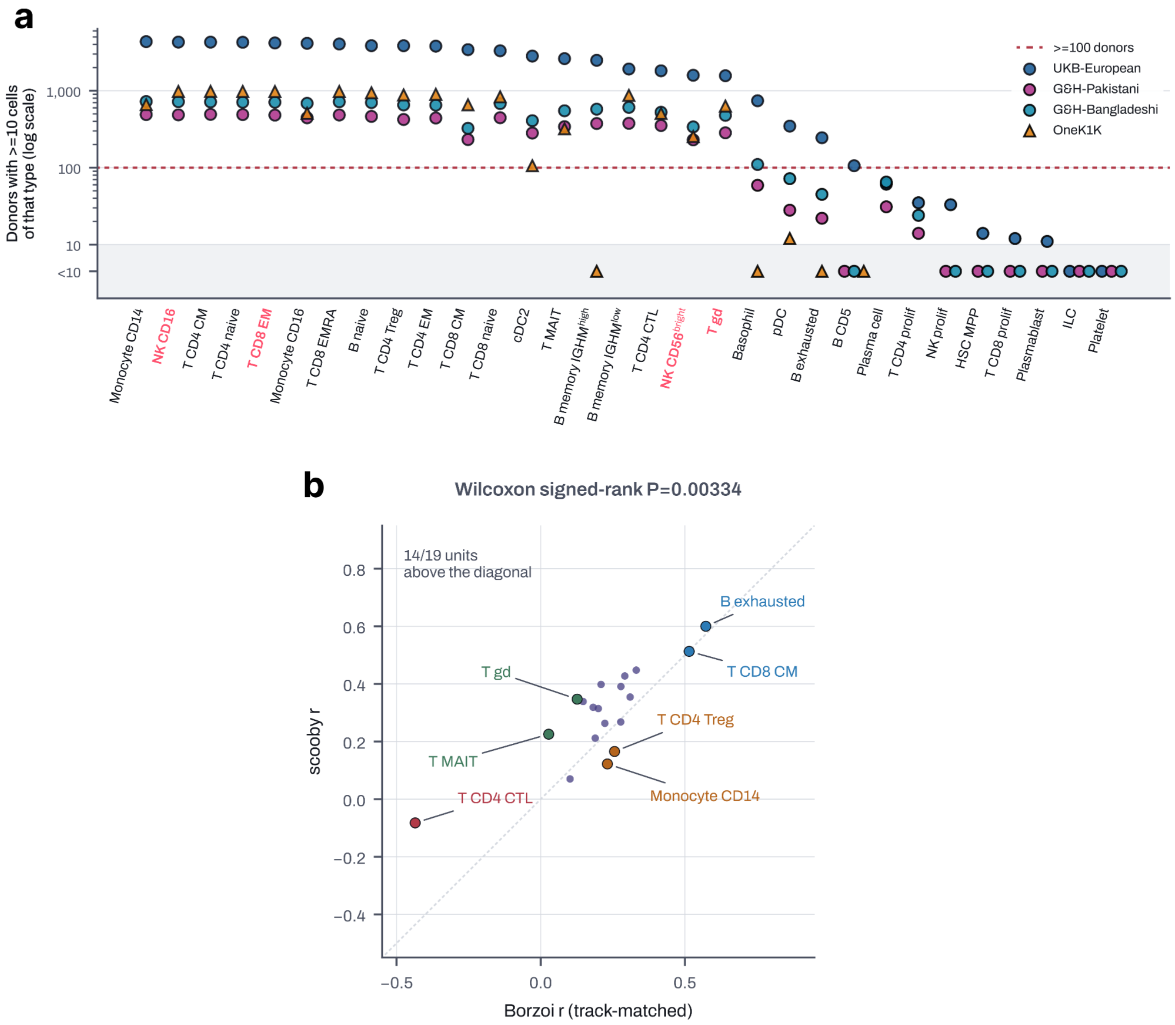


**Supplementary Figure 2.** (**a**) Donors passing quality control (at least 10 cells of that type) per cell type, in each of the three CARDINAL cohorts and the OneK1K cohort; *XCL2*'s 4 cell types cleared this gate in UK Biobank (European ancestry). Donor counts below 10 are shown as <10. (**b**) scooby vs. track-matched Borzoi, per-(cohort, cell type) Spearman correlation between predicted |log2FC| and real |eQTL effect size|, 19 UK Biobank (European ancestry) cell type, the same variants scored by both models per combination (Methods): each point is one combination's paired scooby/Borzoi value (Borzoi on x, scooby on y); the dotted line is y=x, so points above it favor scooby. Paired Wilcoxon signed-rank test, P=0.0033 (shown per panel; Methods).

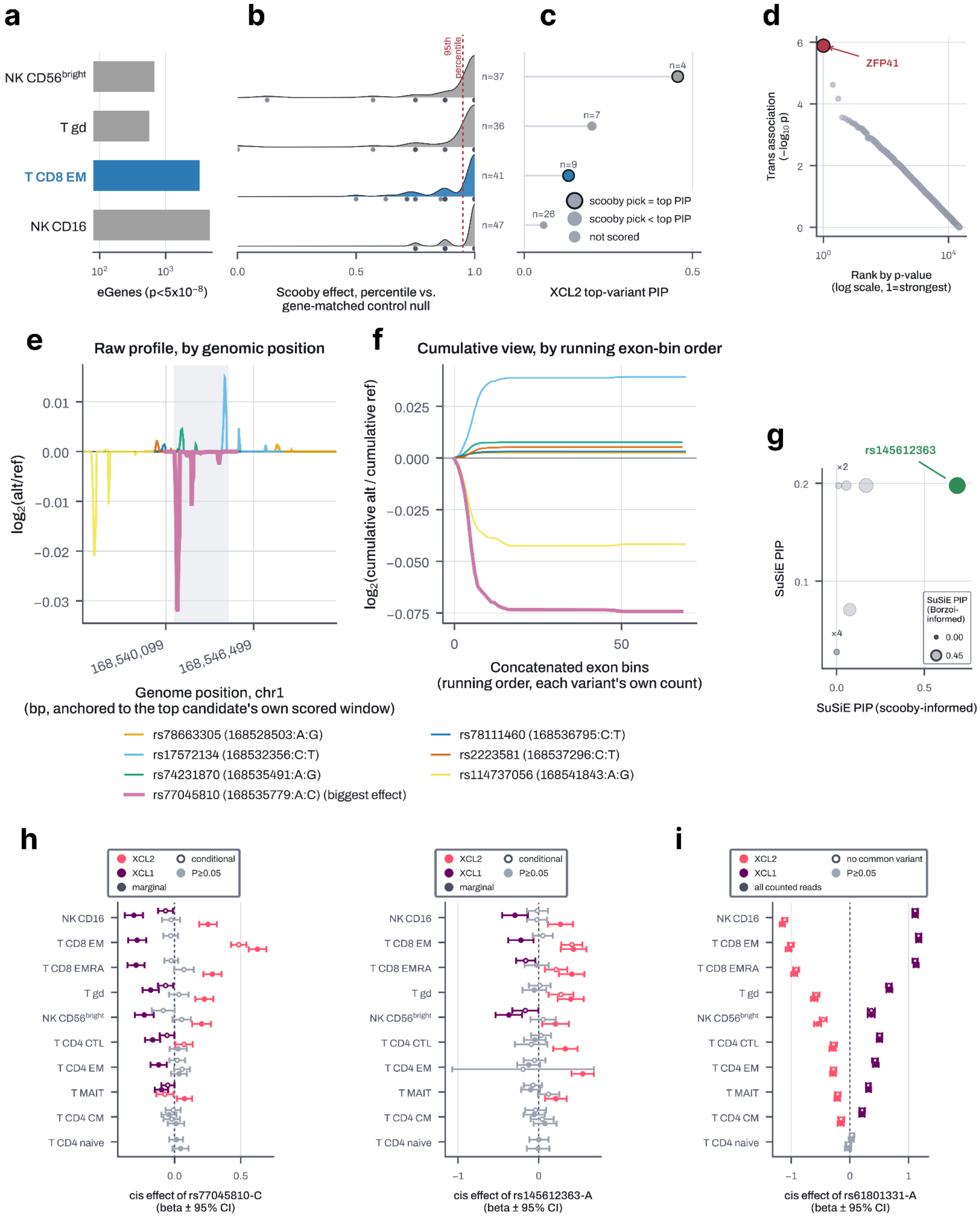


**Supplementary Figure 3.** (**a**-**c**) *XCL2* across its 4 UK Biobank (European ancestry) cell types: (**a**) per-cell type *cis*-eQTL discovery (nominal $P<5×10^{-8}$, of 23 tested); (**b**) scooby-vs-null-control validation, per cell type; (**c**) top-variant PIP of one credible set per cell type (the set with the lowest top PIP; in $CD8^+$ effector-memory T cells, the rs77045810 set), marked if the variant prioritized by scooby (largest |log2FC| among the credible set's scored variants) has the set's top PIP, ties included. **(d)** rs61801331's *trans* effect on *ZFP41*, ranked by p-value against every other gene tested genome-wide (22,327 genes): rank 1, a 19-fold gap to rank 2. (**e-f**) Tied credible set containing rs77045810's, 7 scored candidates' predicted log2(alt/ref) profiles, rsIDs labeled (position in brackets): (**e**) raw profile by genomic position and (**f**) cumulative view by running exon-bin order. (**g**) SuSiE PIP for *XCL2*'s 9 scored candidates vs. the scooby-informed SuSiE PIP. SuSiE PIP resolves 4 SNPs with an equal PIP score, while scooby-informed SuSiE prioritizes rs145612363, highlighted in green. Borzoi-informed SuSiE PIP is encoded as dot size. **(h)** rs77045810 and rs145612363, the two *XCL2* variants resolved by scooby-informed fine-mapping. Each panel shows the variant's effect on *XCL2* and *XCL1* in each cell type (beta ± 95% CI), tested alone (filled) and adjusted for the gene's other independent eQTLs (open); grey, $P \geq 0.05$. The *XCL2* effects mostly remain after adjustment, while the *XCL1* effects mostly do not (Methods). **(i)** Read-level control for rs61801331. Effect on *XCL1* and *XCL2* in each cell type (beta ± 95% CI), counted from all reads (filled) and only from reads that overlap no common variant (open) (Supplementary Note 2).

**Supplementary Table S1.** Feature comparison against tools which might be used to jointly analyse genetic and single-cell data. Legend: ✓ = fully supported; partial = supported with a caveat noted in that cell; ✗ = not supported; n/a = not applicable (no single paired object exists to evaluate the property on). "Consortium pipelines" illustrates a common real-world pattern (per-stage scripts and intermediate files on disk, e.g. sc-eQTLGen WG3, OneK1K's analysis pipeline), not one fixed codebase, so its cells describe the pattern rather than a specific, citable implementation. The donor-major/lazy-out-of-core capabilities for sgkit and PLINK2/pgenlib are further benchmarked in Supplementary Table S3, Supplementary Note 1. MuData, the natural next step from AnnData, does not close the donor-matching problem either: its modalities share one observation axis, with no native way to pair a donor-indexed modality against a cell-indexed one under a one-to-many map. Constructing a *MuData* object from a donor-indexed and a cell-indexed *AnnData*, linked only by a *donor_id* column, does not raise an error but silently unions both axes into one flat observation table, with no one-to-many relationship represented at all.

| **Tool** | AnnData + donor_id convention | MuData / muon | Hail (MatrixTable) | sgkit / VCF-Zarr | PLINK2 / pgenlib | Consortium pipelines (e.g. sc-eQTLGen WG3, OneK1K) | ***cellink*** |
|---|---|---|---|---|---|---|---|
| **Donor + cell axes in one object** | ✗ | ✗ | ✗ | ✗ | ✗ | ✗ (files on disk) | ✓ |
| **Pairing survives filtering on either axis** | ✗ (manual) | partial (shared axis only) | n/a | n/a | n/a | ✗ | ✓ |
| **Native genotype I/O** | ✗ | ✗ | ✓ | ✓ | ✓ | ✓ | ✓ |
| **Lazy out-of-core** | partial (cells only) | partial | ✓ | ✓ (genotype) | partial | n/a | ✓ |
| **Donor-major access** | ✗ | ✗ | ✗ | ✗ default, ✓ if rechunked | ✗ (variant-major) | n/a | ✓ |
| **Assoc. testing driven from the object** | ✗ | ✗ | partial (GWAS) | partial (GWAS) | partial (GWAS) | ✓ | ✓ |
| **scverse-native** | ✓ | ✓ | ✗ | ✗ | ✗ | ✗ | ✓ |

**Supplementary Table S2.** *HiData*'s field vocabulary for the genotype side (*.G.var*), checked by *cellink.validate()* (Methods, "The *cellink* framework") via a *pandera* schema. The full on-disk format specification, including group layout, versioning policy, the required group identifier column, and a runnable conformance-checking example, is at http://hidata.readthedocs.io/en/latest/io/spec.html.

| **Field (*cellink._core.data_fields.VAnn*)** | **On-disk name** | **Type** | **Nullable** |
| --- | --- | --- | --- |
| *chrom* | *chrom* | string | no |
| *pos* | *pos* | int64, >=0 | no |
| *a0* | *a0* | string | no |
| *a1* | *a1* | string | no |

**Supplementary Table S3.** Software benchmark: median (IQR) wall-clock time (milliseconds) across n=10 independent cold-cache trials, for *cellink* and seven established or alternative genetics-data libraries, on chromosome 21 genotypes (4,783 donors × 134,987 variants, MAF≥1%) from UK Biobank and four access patterns (Methods). Each access pattern selects a subset along the indicated axis and loads all entries along the other.

| **Library** | **Single donor (row)** | **Single variant (column)** | **50 random variants** | **50 random donors** |
| --- | --- | --- | --- | --- |
| ***cellink*** | 44.4 (44.2-49.2) | 7.4 (7.2-7.6) | 22.3 (21.0-24.1) | **49.3 (48.4-50.2)** |
| pgenlib | 163.3 (156.4-170.7) | 8.1 (7.6-8.4) | 11.8 (11.4-12.1) | 187.7 (180.7-199.0) |
| bed_reader | 1,217.1 (1,211.0-1,224.2) | 21.8 (21.6-23.6) | 35.6 (34.7-35.9) | 1,413.0 (1,381.2-1,429.0) |
| pandas-plink | 1,067.7 (1,051.9-1,087.8) | 63.6 (57.7-66.5) | 468.5 (446.4-479.0) | 2,557.5 (2,536.3-2,602.4) |
| Hail (MatrixTable, checkpointed) | 3,932.4 (3,768.9-4,084.2) | 5,606.5 (5,152.7-5,826.0) | 6,032.5 (5,971.9-6,172.4) | 11,875.4 (11,733.9-11,992.3) |
| sgkit (from VCF, pre-converted) | 228.7 (218.0-230.9) | 19.1 (18.3-21.3) | 111.1 (109.1-114.1) | 671.6 (661.0-678.9) |
| sgkit (rechunked donor-major) | 38.7 (38.0-39.0) | 230.9 (224.4-236.5) | 237.5 (229.8-250.2) | 875.8 (847.8-882.1) |
| bgen-reader (BGEN) | 6,334.2 (6,252.7-6,497.9) | 4.1 (3.5-4.6) | 18.9 (17.9-21.6) | 6,594.6 (6,561.9-6,667.7) |

| Library | Single donor (row) | Single variant (column) | 50 random variants | 50 random donors |
| --- | --- | --- | --- | --- |
| cyvcf2 (VCF) | 48,728.8 (48,703.8-50,822.8) | 8.2 (7.8-8.6) | 565.6 (496.2-579.9) | 49,153.5 (49,091.5-49,247.1) |

**Supplementary Table S4.** GWAS Catalog accessions for every trait used anywhere in this study. The 24 traits with a listed sample size are the genome-wide colocalization scan's trait set (Methods, "Genome-wide colocalization scan, restricted to eQTLs"). NAFLD is the HEOCA endoderm-atlas negative control and was not part of that genome-wide scan.

| Trait | GWAS Catalog accession | GWAS N |
| --- | --- | --- |
| ADHD | GCST90275149 | 58,286 |
| ALS | GCST005647 | 80,610 |
| AMD | GCST010723 | 105,248 |
| Alzheimer | GCST90027158 | 487,511 |
| Asthma | GCST90473712 | 458,440 |
| COPD | GCST90399694 | 995,917 |
| COVID19_severity | GCST011075 | 1,388,342 |
| ColorectalCancer | GCST90475566 | 446,766 |
| CrohnsDisease | GCST004132 | 40,266 |
| FEV1FVC | GCST007431 | 321,047 |
| FastingGlucose | GCST90002232 | 200,622 |
| Glaucoma | GCST90011766 | 216,257 |
| IBD | GCST004131 | 59,957 |
| IBS | GCST90016564 | 486,601 |
| IPF | GCST009758 | 11,259 |
| IntraocularPressure | GCST90624636 | 82,147 |

| Trait | GWAS Catalog accession | GWAS N |
| --- | --- | --- |
| LungCancer | GCST004748 | 85,716 |
| MultipleSclerosis | GCST90014449 | 325,228 |
| **NAFLD** | **GCST90011885** | **19,264 (HEOCA negative control, not genome-wide-scanned)** |
| Parkinson | GCST009324 | 27,693 |
| RheumatoidArthritis | GCST90837201 | 457,512 |
| Stroke | GCST90104539 | 1,308,460 |
| T1D | GCST90014023 | 520,580 |
| T2D | GCST90473174 | 458,440 |
| UlcerativeColitis | GCST004133 | 45,975 |

**Supplementary Table S5. *cellink* entry points used in this study, and the data-preparation code each one saves.** Lines of data-preparation code executed before each function is called. Steps required to reproduce the Figure 2 results are marked accordingly; cells marked n/a indicate functions not used elsewhere in this study. Calling *run_tensorqtl*, for example, does not only invoke tensorQTL: *cellink* also aggregates single-cell counts to donor-level pseudobulk, constructs the covariate table, and exports the phenotype BED file, covariate TSV, and genotype data in PLINK format, and, optionally, re-imports the tensorQTL output into Python, steps a user would otherwise have to implement directly. Summed across all 33 calls below (as a union of distinct lines, not a per-function total, which would double-count shared internals), this totals 1,370 lines. *cellink* provides further functionality not used in this study and therefore not represented here.

*Application 1 (XCL1/XCL2): data ingestion → eQTL mapping/fine-mapping/colocalization → Scooby scoring*

| # | Function [config] | Preparation lines | Tutorial(s) | Feeds into |
| --- | --- | --- | --- | --- |
| 1 | cellink.HiData.sel | 56 | hidata_basics | Produces a region- or cell type-restricted HiData object, used directly by run_tensorqtl. |
| 2 | cellink.tl.external.run_tensorqtl [cis] | 155 | pseudobulk_eqtl_jaxqtl_tensorqtl | Produces the permutation table with q-values used as the cis_output input to the cis_independent call. |
| 3a | cellink.tl.external.run_tensorqtl [cis_independent] | 150 | pseudobulk_eqtl_jaxqtl_tensorqtl | Produces the independent eQTLs used in the conditional analysis. |
| 3b | cellink.tl.external.run_tensorqtl [cis_nominal] | 151 | pseudobulk_eqtl_jaxqtl_tensorqtl; colocalization | Produces the nominal association table; its phenotype IDs are reused as the cis_output input to the SuSiE fine-mapping call. |
| 4 | cellink.tl.external.run_tensorqtl [cis_susie] | 199 | pseudobulk_eqtl_jaxqtl_tensorqtl | Produces the SuSiE credible sets used by downstream fine-mapping scripts. |
| 5 | cellink.tl.external.run_tensorqtl [trans] | 149 | pseudobulk_eqtl_jaxqtl_tensorqtl | Produces the genome-wide trans-scan ranking table. |
| 6 | cellink.resources.get_gwas_catalog_study_summary_stats | 102 | cell_level_ldsc_analysis; colocalization; gsmap; magma_analysis_tutorial; scdrs_seismic; sclinker | Produces the GWAS summary-statistics table used as the beta2/se2 input to coloc_abf. |
| 7 | cellink.tl.coloc_abf | 32 | colocalization | n/a |
| 8 | cellink.tl.external.resolve_snp_and_exon_bins | 11 | n/a | Produces the SNP context and exon-bin indices used for Scooby/Borzoi variant scoring. |
| 9 | cellink.tl.external.configure_scooby_runner | 4 | scooby | Produces the ScoobyRunner object used by rows 10 and 11. |
| 10 | cellink.tl.external.convert_scooby_lora_checkpoint | 17 | scooby | Produces the converted, directly-loadable checkpoint used for deployment. |

| | | | | |
|---|---|---|---|---|
| *11* | *cellink.tl.external.build_scooby_embedding_scpoli* | *29* | *n/a* | *Produces the donor embedding used as train_scooby's embedding_path argument.* |
| *12* | *cellink.tl.external.train_scooby* | *17* | *scooby* | *Produces the trained checkpoint used as input to row 10.* |

#### *Application 2 (HEOCA GWAS-enrichment): MAGMA gene-level association → scDRS / Seismic / S-LDSC → Cauchy combination*

| # | Function [config] | Preparation lines | Tutorial(s) | Feeds into |
|---|---|---|---|---|
| 13 | *cellink.resources.get_1000genomes_plink_files* | 35 | cell_level_ldsc_analysis; magma_analysis_tutorial; sclinker | Produces the PLINK file set used as *compute_ld_scores_with_annotations_from_bimfile*'s *bfile_prefix* argument. |
| 14 | *cellink.tl.external.download_magma_references* | 95 | n/a | Produces the gene-location file and reference-panel path used by *run_magma_pipeline*. |
| 15 | *cellink.tl.external.get_magma_gene_loc* | 67 | magma_analysis_tutorial | Produces the gene-location file used in the MAGMA annotation step. |
| 16 | *cellink.tl.external.run_magma_pipeline* [*external*] | 93 | scdrs_seismic | Produces the MAGMA output file used by both *run_seismic_torch* and *run_scdrs*. |
| 17 | *cellink.tl.external.run_magma_pipeline* [*reference_panel*] | 86 | scdrs_seismic | Same as row 16. |
| 18 | *cellink.tl.external.run_scdrs* | 46 | scdrs_seismic | Produces per-cell-type p-values used as input to *compute_acat*. |
| 19 | *cellink.tl.external.run_seismic_torch* | 167 | n/a | Produces per-cell-type p-values used as input to *compute_acat*. |
| 20 | *cellink.tl.external.preprocess_for_sldsc* | 134 | cell_level_ldsc_analysis; magma_analysis_tutorial | Produces the filtered *AnnData* used by *compute_celltype_programs* (sclinker flavor). |
| 21 | *cellink.tl.external.compute_celltype_programs* | 50 | sclinker | Produces gene programs used by *generate_sldsc_genesets* and *make_annot_from_bimfile* (continuous mode). |
| 22 | *cellink.tl.external.generate_sldsc_genesets* | 47 | cell_level_ldsc_analysis; magma_analysis_tutorial | Produces *.GeneSet* files used by *make_annot_from_bimfile* (binary mode). |

| | | | | |
|---|---|---|---|---|
| 23 | *cellink.tl.external.generate_gene_coord_file* | 66 | cell_level_ldsc_analysis | Produces the gene-coordinate table used as *make_annot_from_bimfile*'s *gene_coord_file* argument, for both annotation flavors. |
| 24 | *cellink.tl.external.configure_ldsc_runner* [*execution_mode="singularity"*] | 14 | cell_level_ldsc_analysis; sclinker | Produces the *LDSCRunner* object used by rows 25-28. |
| 25 | *cellink.tl.external.make_annot_from_bimfile* [*binary*] | 94 | cell_level_ldsc_analysis; sclinker | Produces the *.annot.gz* annotation file used by *compute_ld_scores_with_annotations_from_bimfile*. |
| 26 | *cellink.tl.external.make_annot_from_bimfile* [*continuous*] | 45 | same | Same as row 25. |
| 27 | *cellink.tl.external.compute_ld_scores_with_annotations_from_bimfile* | 82 | cell_level_ldsc_analysis; sclinker | Produces the *.l2.ldscore.gz* file used by *estimate_celltype_specific_heritability*. |
| 28 | *cellink.resources.get_1000genomes_ld_scores* | 36 | cell_level_ldsc_analysis; sclinker | Produces the LD-score reference used as *estimate_celltype_specific_heritability*'s *ref_ld_chr* argument. |
| 29 | *cellink.resources.get_1000genomes_ld_weights* | 36 | cell_level_ldsc_analysis; sclinker | Produces the LD weights used as *estimate_celltype_specific_heritability*'s *w_ld_chr* argument. |
| 30 | *cellink.tl.external.munge_sumstats* | 134 | cell_level_ldsc_analysis; sclinker | Produces the munged summary statistics used as *estimate_celltype_specific_heritability*'s *sumstats_file* argument. |
| 31 | *cellink.tl.external.estimate_celltype_specific_heritability* | 77 | cell_level_ldsc_analysis | Produces per-cell-type heritability p-values used as input to *compute_acat*. |
| 32 | *cellink.at.compute_acat* | 24 | n/a | n/a (final combined p-value across scDRS, Seismic, and S-LDSC) |

### Supplementary Notes

#### Supplementary Note 1. Software benchmark.

*HiData* stores genotypes as a Zarr[1] array chunked into all donors × 1,024 variants, packed at two bits per call (four calls per byte) and compressed with Blosc LZ4HC. A read decompresses the chunks it touches in parallel threads and unpacks only the requested donors, returning a NumPy array, or a Dask array for out-of-core work. Supplementary Table S3 gives the median (IQR) read duration in milliseconds (cold OS page cache) per library and access pattern. All libraries read hard-call genotypes, except bgen-reader, which returns genotype probabilities by design. On random donor access, *HiData*'s intended pattern (Fig. 2a), *cellink* is faster than all seven libraries: it reads 50 random donors in 49ms, 3.8-fold faster than pgenlib (188ms, the closest competitor), 13.6-fold faster than sgkit reading from a pre-converted VCF-derived store (672ms), 29-fold faster than bed_reader (1,413ms), 52-fold faster than pandas-plink (2,558ms), 134-fold faster than bgen-reader (6,595ms), 241-fold faster than Hail (11,875ms) and 997-fold faster than cyvcf2 (49,154ms), and a single random donor in 44ms, 3.7-fold faster than pgenlib (163ms). Across the 10 trials, *cellink*'s 50-donor reads take 46-57ms and pgenlib's 179-230ms.

As sgkit's default chunking could in principle be rechunked toward a donor-optimized layout, this is tested explicitly: rechunking sgkit's store so the variant axis is unchunked and the sample axis is chunked into 64-donor blocks speeds single-donor access 5.9-fold (229ms to 39ms, faster than cellink's 44ms), but not random donor access (672ms to 876ms; cellink remains 17.8-fold faster), and slows single-variant and 50-random-variant access 12.1-fold and 2.1-fold (231ms and 237ms, vs. 19ms and 111ms).

On variant access, the pattern PGEN and BGEN are laid out for (each variant's genotypes stored contiguously), cellink stays within 1.9-fold of the fastest library. pgenlib reads 50 random variants fastest (11.8ms vs. bgen-reader's 18.9ms and cellink's 22.3ms), and bgen-reader a single variant (4.1ms; cellink 7.4ms, pgenlib 8.1ms, cyvcf2 8.2ms). cyvcf2 reaches 50 random variants through 50 tabix-indexed region queries (566ms).

Converting this chr21 subset from PGEN into *cellink*'s 2-bit Zarr store, a one-time ingest cost rather than a repeated-access pattern, takes a median of 21.2s (IQR 20.7-21.3s across 10 trials, range 20.5-21.8s) via *cellink.io.stream_pgen_to_zarr*. All timings used cellink 0.2.0 and *HiData* 0.1.0 in one LSF job holding 16 cores of an Intel Xeon Gold 6242 node, with libraries interleaved within each trial and the files evicted from the page cache (vmtouch) before each trial.

#### Supplementary Note 2. Opposite-sign *XCL1*/*XCL2* association and read-assignment control.

*XCL1* and *XCL2* are two near-identical copies of the same chemokine gene, arranged head to head on chromosome 1q24.2. Together they are the only ligands of XCR1, the receptor of cross-presenting dendritic cells. The A allele of rs61801331 increases *XCL1* and decreases *XCL2* in all 10 cell types in which both genes are tested, with both effects nominally significant in 9 (Fig. 2f). The same opposite pattern appears in both Genes & Health cohorts and in OneK1K ($P=1.6x10^{-100}$ for *XCL1*, $P=5.7x10^{-50}$ for *XCL2*). It belongs to the haplotype rather than to one variant. The two variants resolved by scooby-informed fine-mapping of *XCL2* behave differently (Supplementary Fig. S3h). rs77045810 and rs145612363 keep their *XCL2* effect after adjusting for *XCL2*'s other independent eQTLs, including rs61801331, most strongly in CD8+ effector-memory T cells ($P=5.9x10^{-59}$ and $9.9x10^{-10}$). Their weaker *XCL1* effects are at most nominal after adjusting for *XCL1*'s eQTLs ($P \geq 0.007$ in all 9 cell types with an *XCL1* eQTL), and neither variant is in an *XCL1* credible set.

Because the two copies are 97-100% identical in their coding exons, a read from one copy can align equally well to the other. This would bias the eQTL only if it depended on genotype, that is, if a variant allele made reads from one gene look like the other. We therefore re-extracted all *XCL1* and *XCL2* reads from the BAM files of the 4,452 UK Biobank donors. 17.0% of unspliced reads match both copies equally well, but CellRanger discards such reads, so they are not counted (0.53% of counted reads match both copies equally). Recounting reads per donor and cell type reproduces the expression matrix (median r=1.00; ≥98% of donors identical in each cell type), after excluding one sequencing pool of 10 donors with truncated BAM files. Three common variants lie at positions where the two copies differ. At one of them, chr1:168540884 in *XCL2*, the A allele carries *XCL1*'s base, and nearly every rs61801331-A haplotype carries this allele. Some *XCL2* reads from these haplotypes therefore match both copies and are discarded, which lowers *XCL2* counts in rs61801331-A carriers, in the same direction as its effect. To exclude this, we repeated the test using only reads that overlap none of the 266 common variants (allele frequency ≥1%) in either gene. These are 81-82% of counted reads, and their assignment cannot depend on genotype. rs61801331 remains opposite-signed in all 10 cell types, with both effects at P<5x10-8 in 9 (4,358 donors; Supplementary Fig. S3i). In the 9 cell types with an effect, *XCL1* effects change by less than 3%, and *XCL2* effects shrink by a median of 4% (at most 18%, in CD56bright NK cells). This is the same shrinkage as when only reads overlapping the three variants are removed. AA donors express 3.77-fold more *XCL1* and 6.9-fold less *XCL2* than GG donors, against 3.65-fold and 7.4-fold with all reads. Read assignment therefore explains a small part of the *XCL2* effect and none of the opposite sign.

#### Supplementary Note 3. Limitations and future directions.

*cellink*'s development is an ongoing effort built on the same scverse community conventions this framework itself extends; we encourage feedback and contributions to continue improving its robustness, scalability, and generality. *HiData*'s native, streamed pairing of genotype directly with the raw, cell-level single-cell object, not a pre-aggregated pseudobulk matrix or a summary-statistics-only interface, is what we want to encourage others to build directly against.

**Limitations.** New methods for single-cell-resolution eQTL testing, colocalization and fine-mapping are appearing rapidly; we will add support for these as the field converges. *cellink* already integrates one, SAIGE-QTL[2], for testing directly on single-cell counts (a Poisson mixed model, no pseudobulk step), but colocalization[3] at that same resolution is not yet integrated, and fine-mapping at that resolution remains open even in the field generally. CASE[4] for instance still fine-maps on per-cell-type pseudobulk summary statistics rather than individual cells. *cellink* also does not yet support perturbation-based single-cell data, or using it to inform eQTL discovery: existing perturbation-response models (GEARS[5], CisTransCell[6]) predict single-cell transcriptional responses to a perturbation but carry no genetic component, and the one line of work that does combine donor genotype with single-cell perturbation/stimulation state, response-eQTL mapping[7], does not build on a general, reusable paired genotype/single-cell object the way *HiData* does.

**Future directions.** The same streaming pattern should extend to remote data too: Zarr's generic remote-store dispatch (via fsspec, over S3, GCS, or HTTP) would let *HiData* read directly from a cloud-hosted store, the access pattern platforms such as UK Biobank's Research Analysis Platform already require. Extending fine-mapping to true single-cell resolution, and adding perturbation-informed and response-eQTL analyses on the same object, are both natural next steps building on the same paired object.
